# TFIIS N-terminal domain containing proteins interact directly with c-MYC through the conserved MB0 motif

**DOI:** 10.64898/2026.12.07.771509

**Authors:** Tristan M.G. Kenney, Adelaide Mitchell, Justin Kale, Thanusi Thavarajah, Emily Branchard, Scott Houliston, Shili Duan, Peter Loppnau, David W. Andrews, Cheryl H. Arrowsmith, Linda Z. Penn

## Abstract

The c-MYC (MYC) oncoprotein is deregulated in a majority of human cancers and is a critical regulator of gene transcription. A deep understanding of the protein-protein interactions between MYC and its cofactors is required to fully understand the complex mechanisms by which MYC regulates transcription. We have previously identified the PP1-PNUTS complex as a novel MYC-interacting complex that is important for MYC function and stability. Here, we show that in addition to PNUTS, MYC also interacts directly with several additional transcriptional regulatory proteins via a conserved TFIIS N-terminal Domain (TND). Importantly, these TND-containing proteins interact with MYC via the highly conserved MYC box 0 (MB0) motif that is functionally important for the full oncogenic activity of MYC. Here, we characterize the direct binding of MYC to seven TND-containing proteins (PNUTS, Elongin A, MED26, TCEA1, IWS1, PSIP1, HDGFL2). We show that MYC interacts with these proteins across a broad range of binding affinities and characterize the residues in MB0 that are essential to this interaction. We also show that the interactions between MYC and all the TNDs are detectable within cancer cells. Together, these data reveal the TND as a novel family of MYC-interacting proteins and suggest a role for MYC in the broader coordination of multiple transcription complexes.

## Introduction

Deregulation of the c-MYC (MYC) oncoprotein occurs in the majority of human cancers, and this deregulation is linked to poor patient prognosis and aggressive disease progression [1]. As a master-regulator of gene transcription MYC controls several cellular processes essential for tumorigenesis, including angiogenesis, biomass accumulation and cellular proliferation [2]. The oncogenic MYC protein is 439 amino acids long and contains an N-terminal transactivation domain (TAD; residues 1-143) and a C-terminal basic helix-loop-helix leucine-zipper (bHLH-LZ; residues 355-439) domain for DNA binding and dimerization with its obligate cofactor, MAX (**Figure 1A**) [3]. Additionally, MYC contains six regions of homology shared amongst the MYC family of transforming oncoproteins (MYC, N-MYC, L-MYC) termed MYC boxes (MBs): MB0, MBI, MBII, MBIIIa, MBIIIb, and MBIV (**Figure 1A**). Three of these MBs (0, I, II) are located within the TAD. MYC is an intrinsically disordered protein and these MBs are thought to function as distinct regions that interact directly with partner proteins to regulate MYC activity [4].

**Figure 1:**
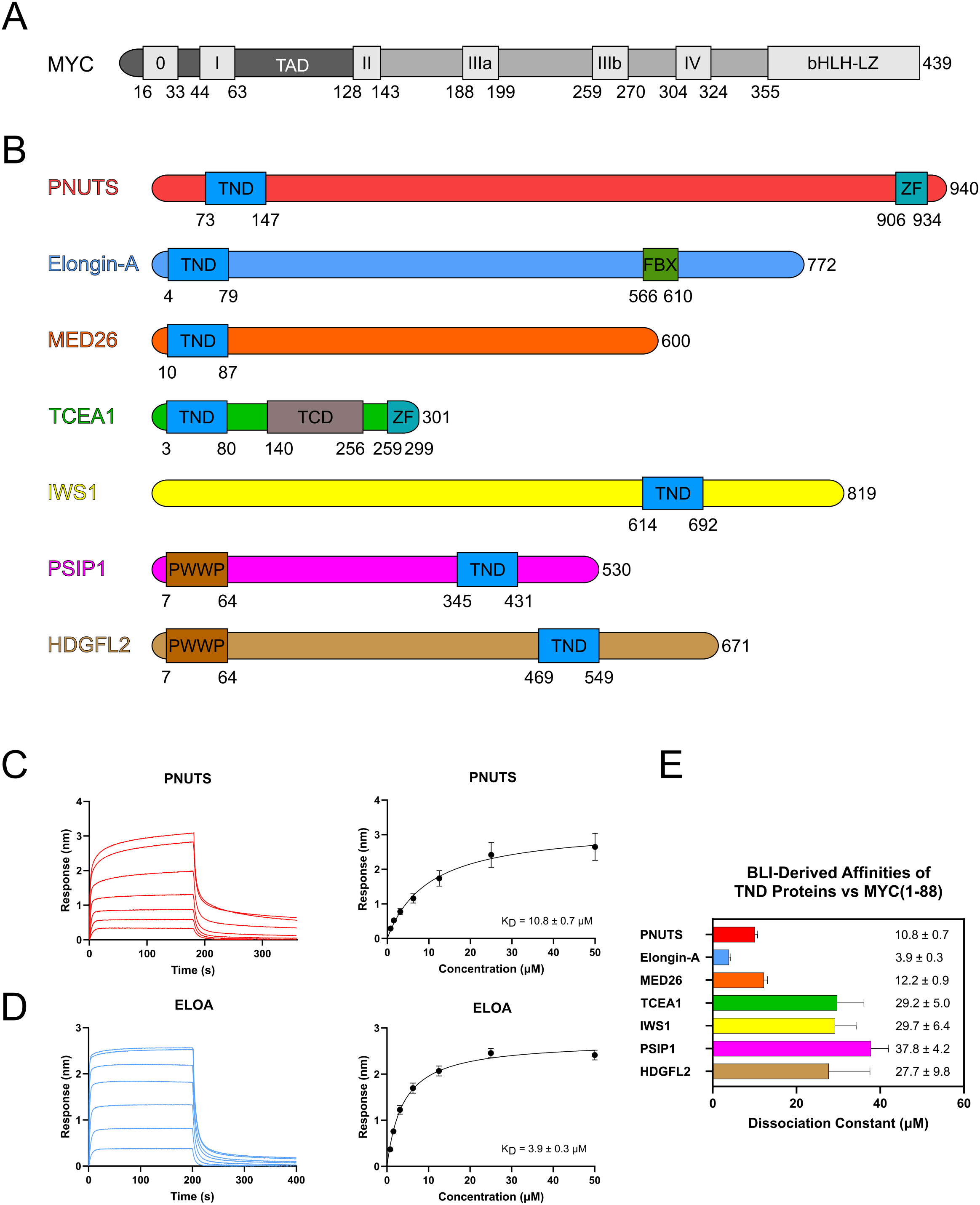
MYC interacts directly with the TND from several transcription factors. **A)** Schematic of full-length MYC, with the TAD, MBs (0, I, II, IIIa, IIIb, IV), and bHLH-LZ positions indicated. **B)** Schematics for the TND proteins assessed in this study with key domains highlighted. The TND-containing proteins are mostly unstructured, with the exception of the listed domains. **C)** Representative BLI sensorgram (left) and steady-state response curve (right) for the interaction between PNUTS_TND_ and MYC_1-88_. **D)** Representative BLI sensorgram (left) and steady-state response curve (right) for the interaction between the Elongin A TND and MYC_1-88_. **E)** Dissociation constants derived by BLI for the MYC_1-88_ interaction with all TNDs showing a distinction in relative binding strength for the PNUTS, Elongin A and MED26 TNDs compared to those from IWS1, TCEA1, PSIP1 and HDGFL2, displayed as average K_D_ value determined from 3 independent experiments ± SD. Steady-state affinities were calculated using the One-Site Binding Model in GraphPad Prism v10.4.1. bHLH-LZ: basic helix-loop-helix leucine-zipper; FBX: F-box; PWWP: Pro-Trp-Trp-Pro domain; TAD: transactivation domain; TCD: TFIIS Central Domain; TND: TFIIS N-terminal Domain; ZF: Zinc-Finger.

MYC MB0 (MYC_MB0_) and MBII (MYC_MBII_) are functionally required for MYC oncogenic activity, yet only a few protein interactors have been identified that directly bind to these MBs [4–11]. This is largely because MYC is highly labile and therefore not readily amenable to binding partner identification via traditional biochemical approaches. Over 25 years ago, McMahon et al. identified transformation/transcription domain–associated protein (TRRAP) as a direct interactor of MYC_MBII_. TRRAP recruits histone acetyltransferase complexes to retain chromatin in the open state [4,5,12,13]. Our group has shown that the oncogenic role of MYC_MB0_ is functionally distinct from MYC_MBII_, a result consistent with the recent identification of direct protein interactors that anchor on MYC_MB0_ [4]. This includes PNUTS (phosphatase-1 nuclear targeting subunit), which recruits protein phosphatase 1 (PP1) to MYC, resulting in dephosphorylation of MYC and its stabilization on chromatin [14]. The domain of PNUTS responsible for this interaction is the <u>P</u>NUTS <u>a</u>mino-terminal <u>d</u>omain (PAD; residues 1-148), a nine α-helix bundle containing an armadillo repeat followed by a TFIIS N-terminal domain (TND) at its C-terminus [11]. The MYC_MB0_ interaction occurs with a highly conserved surface on the TND region of PAD, raising the question of whether other TND proteins may also interact with MYC_MB0_ directly *in vitro* and/or in cancer cells.

The namesake of the TND is transcription elongation factor A protein 1 (TCEA1; formerly TFIIS), a stimulator of RNAPII elongation rate, however; the domain is shared amongst numerous transcription factors with broad functions [15–17]. In addition to PNUTS and TCEA1, a TND has been characterized in i) Elongin A, ii) Mediator subunit 26 (MED26), iii) interacts with SUPT6H protein 1 (IWS1), iv) PC4 and SFRS1-interacting protein (PSIP1) and v) hematoma-derived growth factor-related protein 2 (HDGFL2) (**Figure 1B**) [18]. Most TNDs are flanked at both termini by intrinsically disordered regions, however, both PNUTS and IWS1 are preceded by an N-terminal armadillo repeat to form a structured module twice as large as the TND. The TND itself is a right-handed 5 α-helix bundle with a C-terminal basic patch that serves as an interaction scaffold for a diverse array of short linear motifs (SLiMs) termed “TND-interacting motifs” (TIMs) [18]. These SLiMs, while diverse in sequence length and composition, share distinct features that enable interaction with the TNDs, notably a short α-helix followed by an acidic linker and an optional aromatic motif (FxGF), which is suggested to be a requirement for binding to the TNDs of the H3K36me3 readers PSIP1 and HDGLF2. In MYC_MB0_, these regions correspond roughly to residues V19-Y24 (α-helix) and D26-E29 (acidic linker), as well as two aromatic residues (F31-Y32) that do not conform to the proposed FxGF motif [11]. While 81 proteins containing putative TIM sequences have been identified, MYC_MB0_ was not reported among them [18]. Here, we use biophysical analyses to evaluate and compare the interaction between MYC and the seven TND-containing proteins. We observe direct interaction between MYC and all TND-containing proteins by biolayer interferometry (BLI) and show that all but HDGFL2 can be readily detected by nuclear magnetic resonance (NMR) spectroscopy, and that the interaction can be mapped back to MYC_MB0_. We also show that the MYC-TND interactions can be observed in cells. Together, our data suggests a role for MYC_MB0_ in the coordination and recruitment of several transcriptional complexes via the conserved TND motif and helps to further define the properties of the TIM SLiM. Furthermore, our work reveals several novel direct interactors of the MB0 motif that may hold important roles in MYC-dependent transcriptional activity and that suggest a role for MB0 in the control of multiple protein-protein interactions.

## Results

### TND-containing proteins interact directly with MYC

To investigate whether the N-terminal region of MYC containing MB0 (MYC_1-88_) binds to TND-containing proteins in addition to PNUTS, we evaluated binding of PNUTS, TCEA1, Elongin A, MED26, IWS1, PSIP1 and HDGFL2, using BLI. To permit direct quantitative comparison, C-terminally biotinylated MYC_1-88_ was immobilized on streptavidin-coated biosensors and dipped into increasing concentrations of each TND-containing protein. We observed direct interactions with MYC for all TNDs, with fast on- and off-rates, precluding curve fitting to the sensorgrams. However, binding affinities were successfully measured by curve fitting to the steady-state response values. We measured the PNUTS K_D_ at 10.8 ± 0.7 µM, which is in agreement with previously published values for the MYC-PNUTS interaction (**Figure 1C**) [11]. Elongin A interacted with MYC with a binding affinity of 3.9 ± 0.3 µM (**Figure 1D**). MED26, a metazoan-specific subunit of the mediator complex, interacted with a K_D_ of 12.2 ± 0.9 µM (**Figure 1E**). The binding affinities were all weaker for interaction with the TNDs of IWS1, TCEA1, HDGFL2 and PSIP1, ranging between 27 and 40 µM (**Figure 1E**).

### MYC interacts directly with TND proteins via their C-terminal pocket

To further examine and map the interactions between MYC and the TND proteins, we performed ^1^H-^15^N Heteronuclear Single Quantum Coherence (HSQC) NMR experiments with 50 µM of uniformly ^15^N-labeled TND proteins and several concentrations of unlabeled MYC_1-88_. For Elongin A we observed chemical shift perturbations (CSPs) of several residues, with some of the largest changes observed for A44, N53, Q71, and K73 (**Figure 2A**). At higher MYC_1-88_ concentrations we also observed line broadening in multiple resonances, but in all cases CSPs could be measured. Line broadening occurs when the bound and unbound states are in an intermediate exchange regime on the NMR timescale, resulting in less intense or invisible peaks in the spectrum [19]. A similar pattern of CSPs were observed in titrations with most of the other TND proteins, including MED26, TCEA1, and IWS1 where the largest CSPs occur within α-helices 3, 4 and the C-terminus of α-helix 5 of the respective TNDs (**Figure 2B**). We observed similar magnitudes of CSPs in Elongin A and PNUTS, followed by similar magnitudes in MED26 and TCEA1, while IWS1 had small changes with no effects on surrounding residues. PSIP1 did not show the same magnitude or pattern of CSPs upon titration with MYC_1-88_, with a few stronger perturbations around V408 at the N-terminus of α-helix 5 (**Figure 2B**). Despite the interaction observed by BLI, we did not observe any region with significant CSPs in HDGFL2 (**Figure 2B**). Uniform CSPs were measured throughout the HDGFL2 TND, suggesting that the interaction observed with MYC_1-88_ was non-specific.

**Figure 2:**
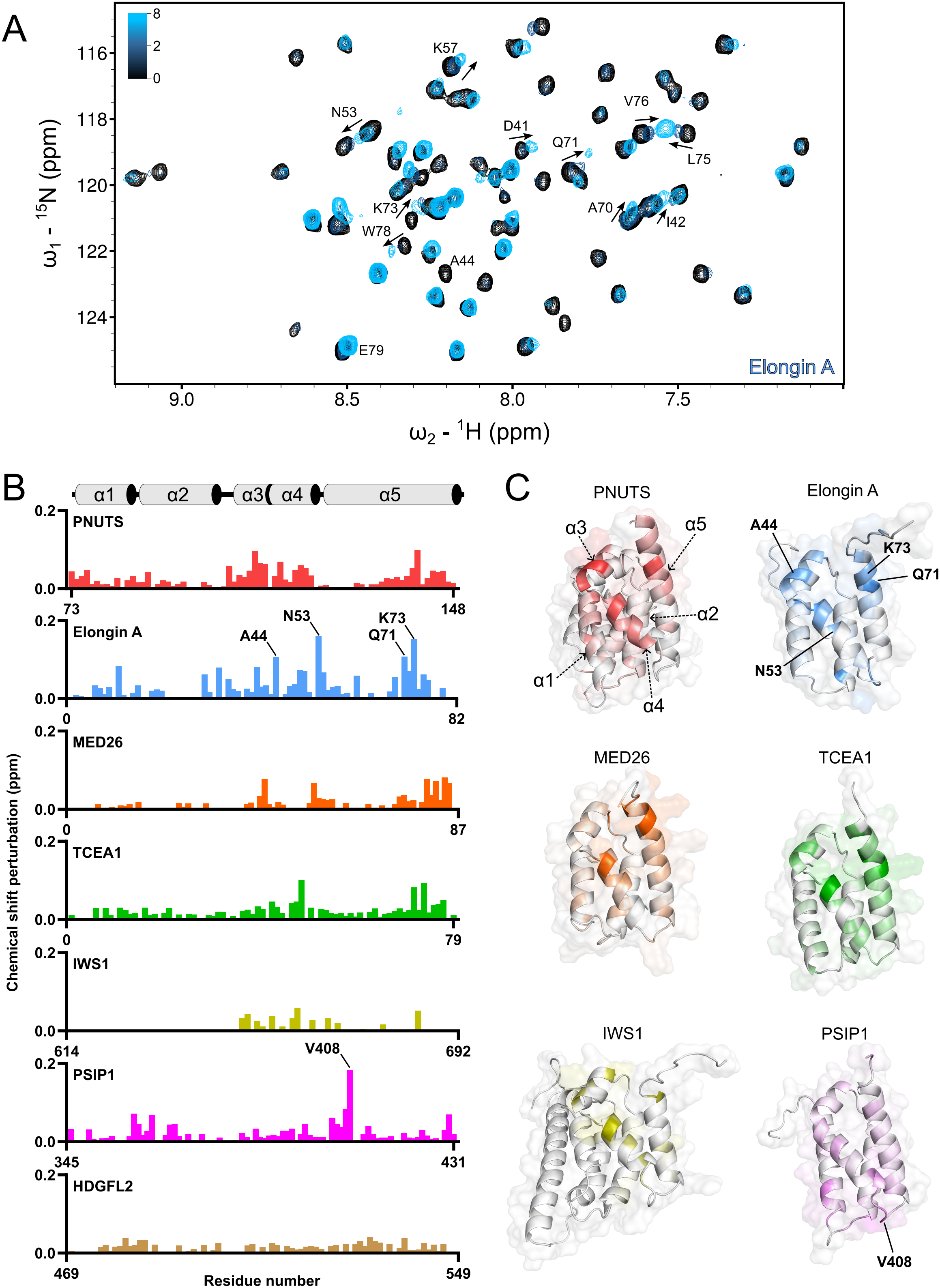
The C-terminal pocket of the TND interacts directly with MYC_1-88_. **A)** HSQC NMR spectrum of the ^15^N-labeled TND from Elongin A titrated with unlabeled MYC_1-88_. Several residues in the C-terminus of the TND that undergo chemical shift perturbations are indicated. **B)** Chemical shift perturbations in all TNDs upon addition of 8 molar equivalents of MYC_1-88_. Schematic of the overall TND structure is shown at the top of the graphs, demonstrating that the majority of perturbations occur in helices 3-5. **C)** NMR models of interacting TND proteins colored based on chemical shift perturbation intensity. Models used were 6VTI (PNUTS), 6ZUZ (ELOA), 6ZV3 (MED26), 6ZUY (TCEA1), 6ZV1 (IWS1), and 6ZV0 (PSIP1) [11,18,47].

Mapping the CSPs in each TND onto the sequence allows for a direct comparison of the MYC_1-88_ binding site for each TND protein. For the TNDs of Elongin A, MED26, IWS1, and TCEA1, we observed the same binding fingerprint as we observed for PNUTS, mapping to a shallow pocket at the C-terminus of the TND (**Figure 2C**). PSIP1, however, does not behave like the other TNDs, with one primary cluster of large CSPs at the N-terminus of α-helix 5. The sites identified at the C-terminus of the TNDs were previously implicated in TIM binding by others (**Figure 2C**) [18].

### MB0 drives the MYC-TND interaction

We previously showed that the PNUTS-MYC interaction is anchored by the hydrophobic stretch of amino acids P_21_YFY_24_ within the core of MB0, with subtle effects upon binding across the rest of MB0 and distal CSPs in MBI [11]. To more precisely map the region of MYC interacting with the wider TND family proteins, we performed titrations of TND proteins with uniformly ^15^N-labelled MYC_1-88_ detected by ^1^H-^15^N HSQC NMR experiments. HDGFL2 was omitted from this experiment as we did not observe specific binding of HDGFL2 to MYC_1-88_ in the reciprocal NMR titrations (**Figure 2B**). Upon titration with unlabelled Elongin A, we observed several changes within the hydrophobic region of MB0, including line broadening in F23, Y24 and C25, with additional measurable perturbations in V19, Q20, D26 and E27 (**Figure 3A**). Unlike in the TNDs, line broadening that occurred in MYC_1-88_ resulted in no measurable CSPs for those residues. Together we can see significant changes occurring across the V19-E27 peptide sequence of MYC, with an average CSP of 0.0355 ppm, compared to the average of 0.0061 ppm across all of MYC_1-88_ when titrated with Elongin A (**Figure 3B**).

**Figure 3:**
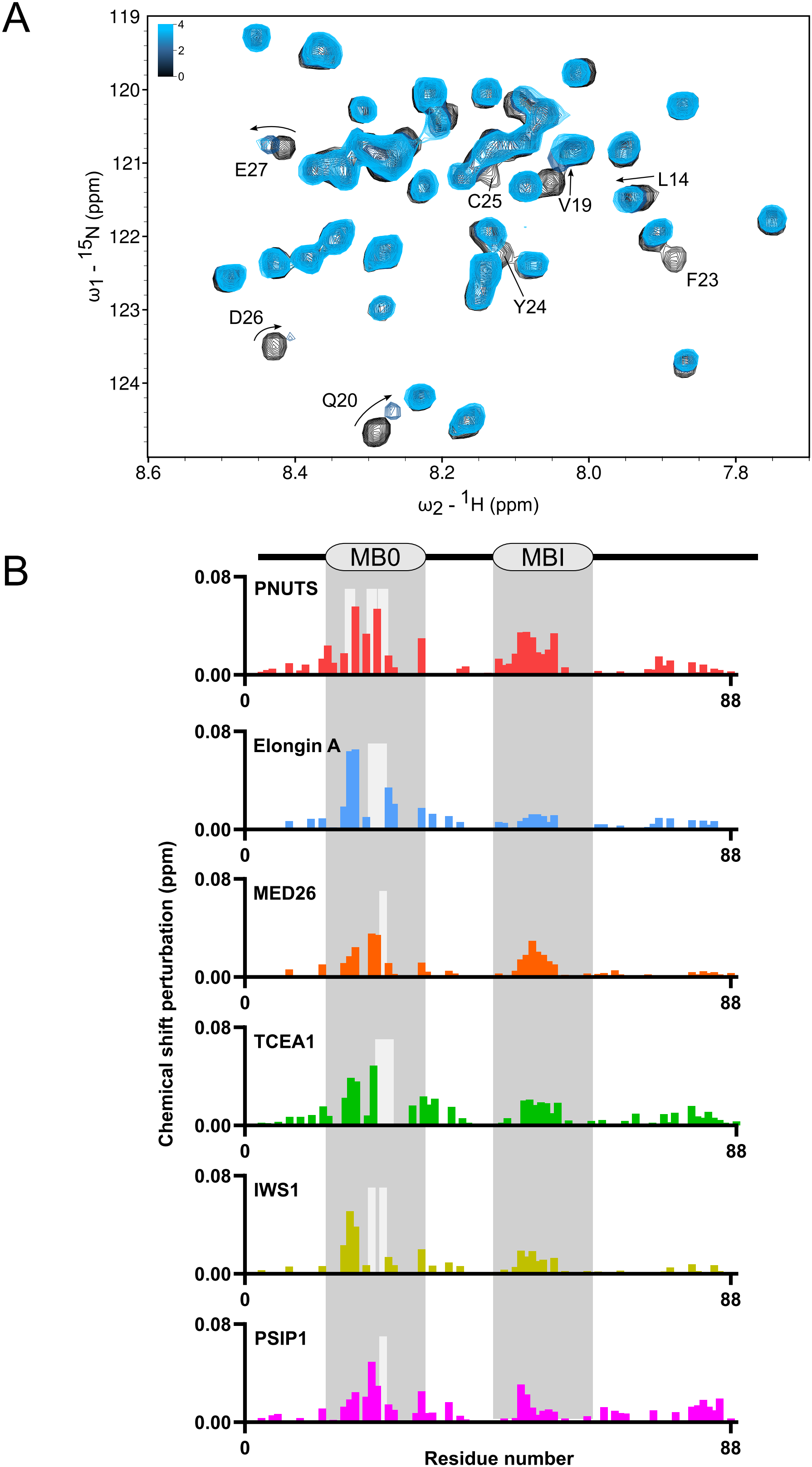
MB0 is central to all MYC-TND interactions. **A)** HSQC NMR spectrum of ^15^N-labeled MYC_1-88_ titrated with unlabeled TND from Elongin A. Resonances within MB0 that are undergoing interaction-induced changes are indicated. The regions of the spectrum containing glycine, serine, and side-chain resonance have been omitted for clarity. **B)** CSPs in MYC_1-88_ upon titration with 4 molar equivalents of the indicated TNDs, with the positions of MB0 and MBI indicated in the schematic above. Residues that broadened beyond detection are indicated by light grey bars.

For the other TND proteins, we observed similar patterns of both line broadening and CSPs in MB0 (**Figure 3B**). Line broadening and the largest CSPs occur in MB0, with smaller perturbations in MBI, in agreement with what we have previously observed with the PNUTS TND [11]. In general, effects were observed in MB0 spanning residues V19-E27, with smaller effects in MBI residues W50-L56. Despite the difference in interaction site observed on the PSIP1 structure compared to the other TNDs, we observed the same effects on the MYC-side of the interaction, indicating that MB0 is also the anchor-point for this interaction (**Figure 3B**).

To further validate that the MYC-TND interactions are anchored by MYC_MB0_, we performed a series of alanine-scanning fluorescence polarization (FP) assays with the TNDs that bound to MYC with the highest affinity (PNUTS, Elongin A, MED26). Briefly, a series of tetramethylrhodamine (TMR)-labeled MYC peptides spanning residues 6-32 (TMR-MYC_6-32_) were synthesized with a series of alanine mutations across the entire peptide. This series of peptides was assayed against PNUTS, Elongin A and MED26 in an FP assay to observe the effects of each alanine mutation. The wild-type binding affinities of TMR-MYC_6-32_ were 0.251 µM, 0.425 µM, and 1.48 µM for PNUTS, Elongin A, and MED26, respectively **(Figure 4A**). In general, mutation of residues in the stretches D13-D17 and Y22-Y32 resulted in reduced binding between TMR-MYC_6-32_ and the TND-containing proteins (**Figure 4B**). Combinations of mutations in the hydrophobic core of MB0 (Y22A/F23A/Y24A or F23A/Y24A) destabilized the binding further, with 7.72-fold, 13.48-fold, and 20.31-fold increases in K_D_ compared to the wild-type peptide for PNUTS, Elongin A and MED26, respectively **(Figure 4B**). Overall, our data suggests that the two acidic stretches in MB0 (D13-D17, D26-E29) and the hydrophobic region (Y22-Y24) all contribute to the interactions with the TNDs.

**Figure 4:**
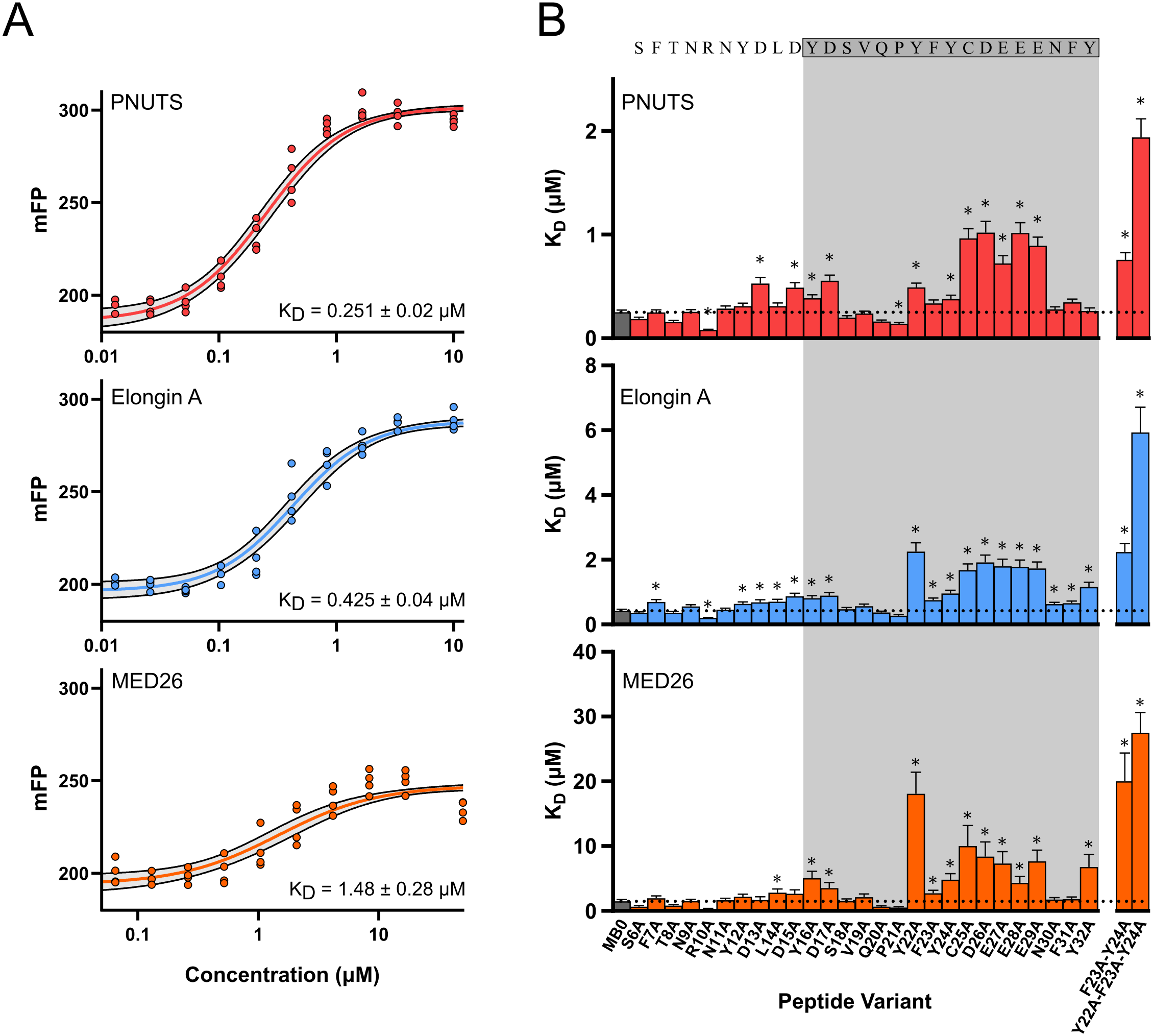
The hydrophobic core of MB0 is critical for interaction with the TND. **A)** FP binding curves for PNUTS, Elongin A, and MED26, with K_D_ values listed on each respective graph. Four independent replicates were measured for each TND. The curves were fitted to the Hill equation, with 95% confidence intervals displayed by the black upper and lower bounds with grey shading. **B)** Summary of alanine scanning K_D_ estimates for TMR-MYC_6-32_ binding to PNUTS, Elongin A, and MED26. A horizontal dotted line denotes the K_D_ estimate for the wild-type peptide. Double (F23A/Y24A) and triple-mutant (Y22A/F23A/Y24A) peptide K_D_ values are shown to the right of the graphs. The sequence of the peptide is displayed along the top of the graphs, with the MB0 sequence shaded in grey. K_D_ values that are statistically significantly different from the wild-type peptide are indicated by the asterisks, based on ANOVA with Bonferroni correction for multiple comparisons. * = adjusted *p* <0.05.

### MYC interacts with TND proteins in cells

As the TND-containing proteins and MYC are key regulators of gene transcription, we investigated the MYC-TND interactions in cells. We performed a proximity ligation assay (PLA) to investigate whether each of the TND-containing proteins was in the proximity of MYC in cells. Briefly, MCF10A cells ectopically expressing empty vector or one of the N-terminally V5-tagged full-length TND-containing proteins, were seeded and examined for PLA signal with endogenous MYC protein. Signal was measured using anti-V5 and anti-MYC antibodies. Consistent with our BLI binding studies with the purified TNDs, we observed PLA foci formation for all TND-containing proteins with MYC, albeit with different numbers of foci depending on the interactor (**Figure 5A**). PNUTS, MED26 and TCEA1 all had PLA signal significantly elevated relative to the empty vector control and were not significantly different between each other. Elongin A and IWS1 were enriched to a higher level than the other interactors, despite IWS1 interacting weakly in BLI and NMR experiments. Both HDGFL2 and PSIP1 were detectable, but resulted in significantly fewer foci relative to PNUTS, in agreement with the weak interaction data *in vitro* (**Figure 5B**).

**Figure 5:**
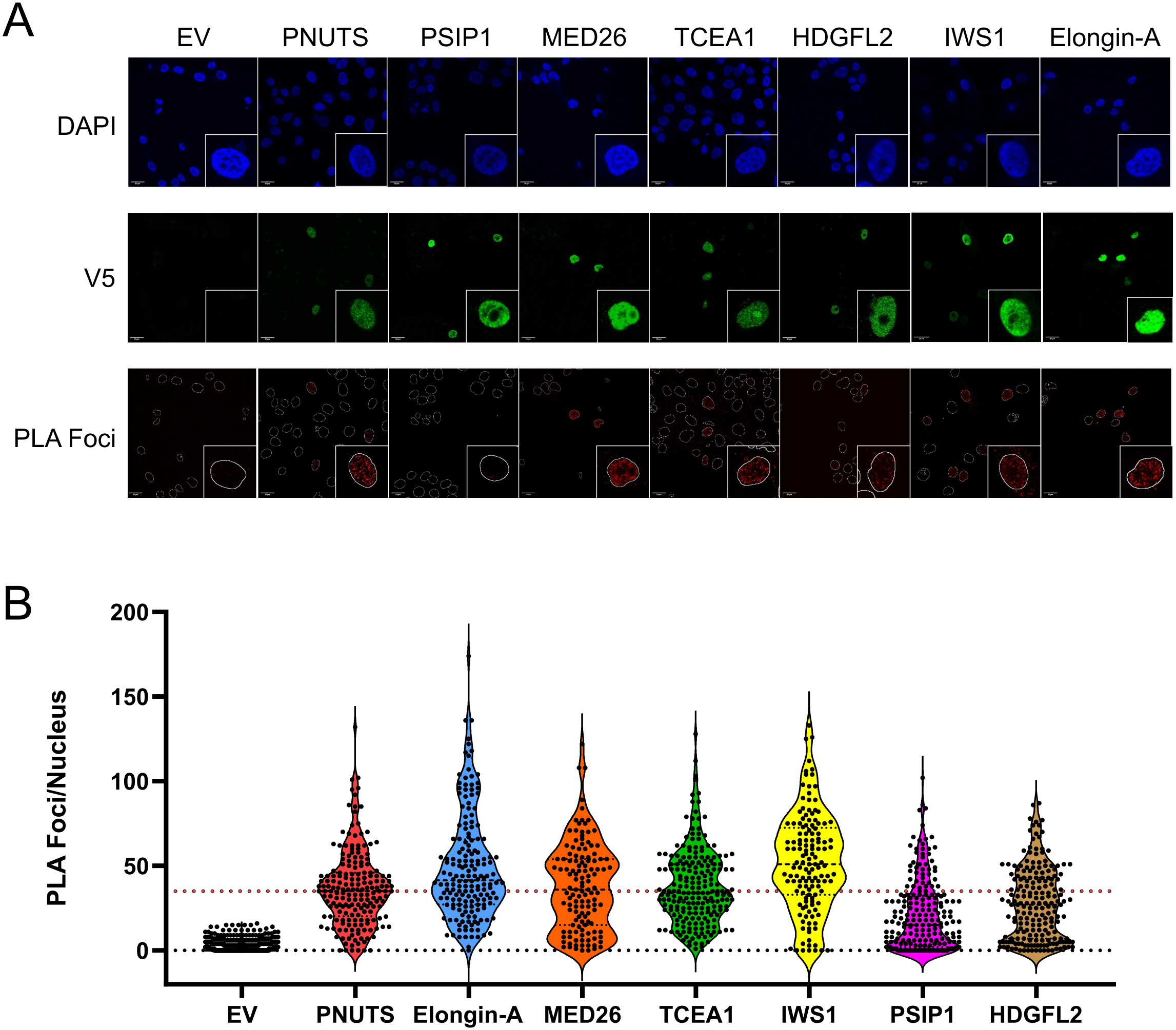
Measurement of intracellular MYC-TND interactions by the proximity ligation assay. **A)** Representative microscopy images of PLA in MCF10A cells. PLA was measured between endogenous MYC protein and ectopically expressed V5-tagged TND proteins, using anti-MYC (N262) and anti-V5 antibodies. Nuclei are stained with DAPI. **B)** Quantification of nuclear PLA foci between MYC and all TND-containing proteins compared to PNUTS. Similar PLA signal was observed between PNUTS, MED26 and TCEA1. Significantly higher PLA signal was observed between MYC and Elongin A, as well as MYC and IWS1, when compared to PNUTS. Significantly lower PLA signal was observed between MYC and PSIP1, as well as MYC and HDGFL2, compared to PNUTS.

## Discussion

Here, we have expanded the set of validated direct MYC interactors to include the TND family of proteins and broadened the definition of the TIM to include the MB0 region of MYC. This conclusion is supported by multiple lines of evidence including BLI and NMR data showing that MYC interacts with a pocket, similar to that of the TND within PNUTS_PAD,_ in multiple TND-containing proteins (**Figures 1-3**). Further, we demonstrate using an alanine scanning FP assay that MB0 is at the core of the interaction with the TNDs (**Figure 4**). Finally, we show by PLA that in cells all these TND proteins can be in close proximity to endogenous MYC (**Figure 5**). Moreover, the similarities and differences in binding of MYC to the TND proteins suggests that it may be possible to block both single or multiple interaction partners binding with small molecules or other modalities to target MYC oncogenic function therapeutically.

The identification of novel protein-protein interactions of the MYC oncoprotein suggests a previously unappreciated complexity in MYC function. Our demonstration that the TND sequences of proteins examined here constitute a direct interaction module for MYC_MB0_ provides further evidence for coordination of a broad network of protein-protein interactions involved in regulation of gene transcription by MYC [4,14]. Moreover, it appears that MYC is at the centre of a network of protein-protein interactions, coordinating subunits of transcriptional and epigenetic regulatory complexes to prime chromatin for processing and drive hyper-transcription. This includes, for example, TBP [20–22] and TFIIF [4] of the RNA polymerase II (RNAPII) pre-initiation complex (PIC), WDR5 of the MLL histone methyltransferase [8], the histone acetyltransferase-associated scaffolding subunit, TRRAP [5] and the PP1-PNUTS complex as a stabilizer of cellular MYC [11,14].

The TND-containing proteins exhibit a broad range of biological functions at the level of transcription [17]. For example, the PP1-PNUTS phosphatase complex, in addition to the stabilization of MYC, aids in the dephosphorylation of the RNAPII CTD for the control of polymerase speed [23], pause-release [24,25], RNAPII degradation [26] and termination [27]. The Elongin complex, consisting of Elongin A and Elongin B/C, stimulates RNAPII elongation rate by regulating promoter-proximal pausing [28], and forms a Cullin-RING E3 ligase complex with Cul5 and Rbx1 to ubiquitylate and degrade stalled or backtracked polymerase [29–31]. The TND of Elongin A facilitates interactions with several transcriptional regulators, notably as a loading factor for Mediator at promoters in stress-response genes [32,33]. Mediator is a scaffolding complex that bridges initiation and elongation via interactions with TFIID and the Super Elongation Complex, with MED26 serving as a metazoan-specific component that interacts directly with factor EAF1 and TAF7 [34,35]. Mediator has also been shown to regulate MYC expression via Super Elongation Complex recruitment [34]. TCEA1 stimulates RNAPII elongation rate [36], rescues backtracked polymerase [37,38], and is a component of the preinitiation complex [39]. The IWS1-SUPT6H complex stimulates H3K36me3 marks at active genes [40], recruits mRNA processing factors [41], and scaffolds several factors by interacting directly with the TNDs of Elongin A, TCEA1, PNUTS, PSIP1 and HDGFL2 [18]. The histone reader-containing TND proteins PSIP1 and HDGFL2 are paralogs that can function as histone chaperones to aid in RNAPII transcription elongation [42]. Our results suggest that MYC interacts with all TND-containing proteins but HDGFL2, suggesting that the MYC_MB0_-TND interaction is well conserved to help MYC orchestrate multiple stages of transcription.

Interestingly, the TND-containing proteins with the strongest direct interaction with MYC_MB0_ (PNUTS, Elongin A, MED26) all play a distinct role in the switch from initiation to productive elongation, indicating a potentially important role for MYC at this stage of transcription [17]. To visualize how MYC simultaneously coordinates interactions with factors involved in pre-initiation, initiation, pause-release and elongation, we propose a model where MYC orchestrates transcription by forming transient interactions with many transcription factors in the vicinity of active genes (**Figure 6**). These transient interactions would help keep other transcription factors in proximity of the rest of the transcription machinery at elevated local concentrations, prompting efficient hand-off to RNAPII for transcription. Further work to better understand the interplay between these different interactions in a cellular context will be important to decipher the precise role of each of these interactions in the context of transcription. Insights gained from future research into the role of MYC and the TND-containing proteins will help better understand the role MYC plays in gene transcription.

**Figure 6:**
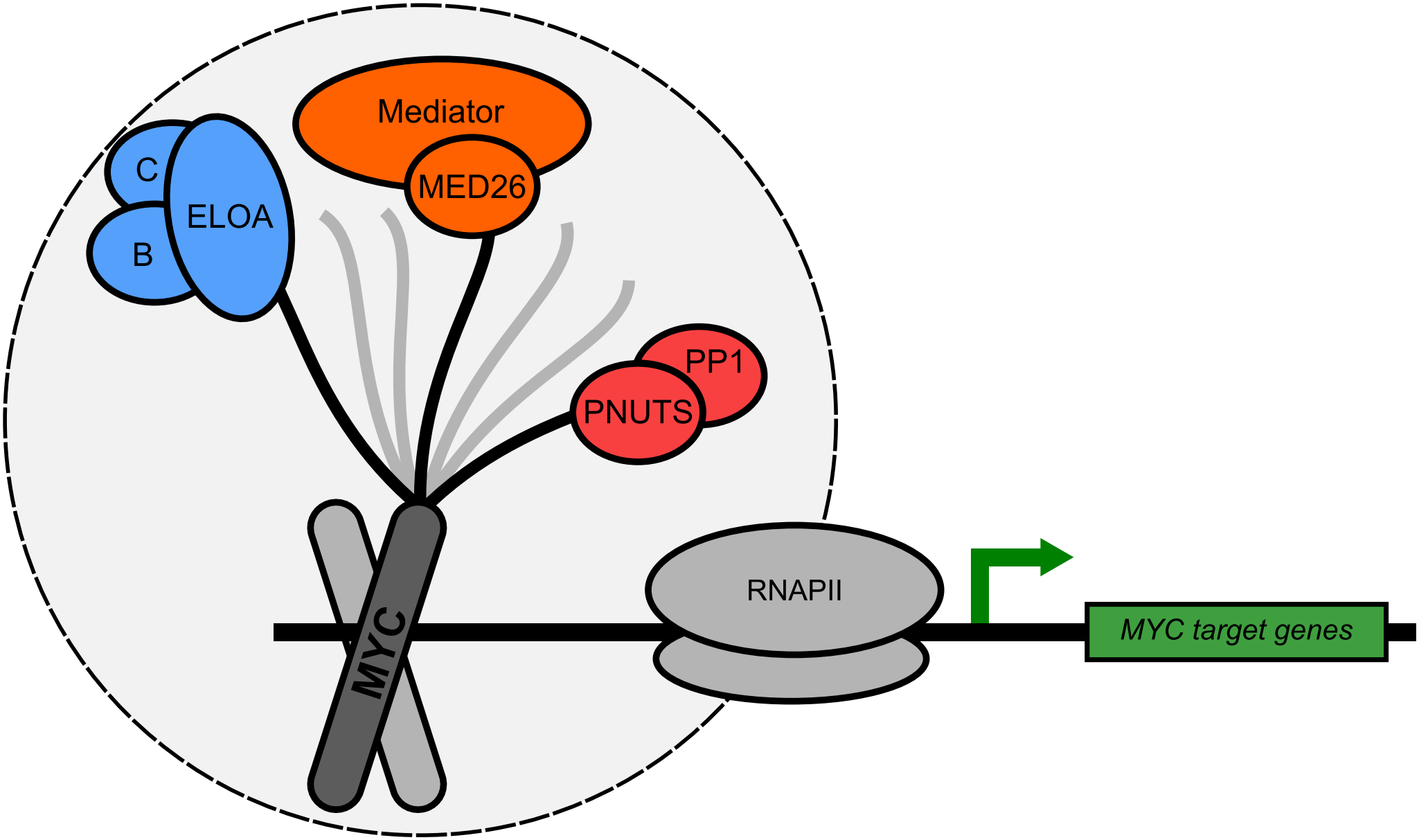
Model of MYC acting as a TND-interacting scaffold in transcription. MYC-MAX binds DNA at E-boxes and is capable of forming several interactions with different TND-containing complexes through MB0 at the MYC N-terminus. These complexes are kept in the vicinity of RNAPII to efficiently interact and drive transcription forward.

## Materials and Methods

### Protein Expression and Purification

TND domains from TCEA1 (1-79), MED26 (1-87), Elongin A (26-108), PSIP1 (345-431), PNUTS (1-148) and HDGFL2 (469-549) were subcloned into the pET28-MHL vector (RRID: Addgene_26096), which contains an N-terminal 6xHis tag followed by a TEV cleavage site. The IWS1 TND (550-692) was subcloned into the pET28-MKH8SUMO (RRID: Addgene_79526), which contains an N-terminal 8xHis followed by SUMO protein and a TEV cleavage site. All proteins were expressed using *E. coli* BL21 codon plus cells via IPTG induction overnight at 16°C. Cell pellets were resuspended in lysis buffer (1xPBS + 350 mM NaCl, 2 mM β-ME, 5% glycerol, 3 mM imidazole, 1 mM PMSF) and lysed by sonication using a Misonix S-3000 sonicator for 10 minutes total processing time. TNDs were purified by TALON metal affinity resin (Takara) followed by gel filtration using a HiLoad Superdex 75 16/60 column (GE Healthcare) equilibrated in NMR buffer (20 mM HEPES pH 6.9, 200 mM NaCl, 2 mM DTT, 5% glycerol). For IWS1, prior to gel filtration, the 8xHis-SUMO tag was removed by TEV cleavage overnight in dialysis (1xPBS, 2 mM β-ME, 5% glycerol) followed by re-binding to TALON resin to remove the 8xHis-SUMO and TEV. Proteins were flash frozen in liquid nitrogen and stored at -80°C until use.

MYC_1-88_ for NMR studies was expressed from the pNH-TrxT (RRID: Addgene_26106) vector, containing a 6xHis-thioredoxin tag followed by a TEV cleavage site. C-terminally biotinylated MYC_1-88_ constructs used for binding assays was expressed from a modified pET15-MHL (RRID: Addgene_26092) vector containing an N-terminal 6xHis-thioredoxin tag and a C-terminal AviTag. Proteins were expressed using *E. coli* BL21 codon plus cells or *E. coli* BL21 cells co-transformed with pCDF-BirA (GenBank ID: JF914075) for biotinylated proteins [43]. Cell pellets were resuspended in MYC lysis buffer (50 mM Na_2_HPO_4_ pH 8.0, 10 mM Tris pH 8.0, 100 mM NaCl, 5% glycerol, 3 mM imidazole, 5 mM β-ME, 1 mM PMSF) and lysed by sonication using a Misonix S-3000 sonicator for 10 minutes total processing time. MYC proteins were purified using Ni-NTA metal affinity chromatography, with an additional wash containing 1 mM D-biotin for the biotinylated proteins. The 6xHis-thioredoxin tag was cleaved from non-biotinlylated MYC_1-88_ by incubating with TEV protease overnight in dialysis (50 mM Na_2_HPO_4_ pH 8.0, 10 mM Tris pH 8.0, 100 mM NaCl, 5% glycerol, 5 mM β-ME), then further purified with TALON resin to remove the 6xHis-thioredoxin and TEV. Proteins were then purified by gel filtration using a HiLoad Superdex 75 16/60 size exclusion column (GE Healthcare) equilibrated with NMR buffer. Proteins were diluted to 2 mg/mL prior to flash freezing in liquid nitrogen and storage at -80°C.

All unlabeled proteins were grown in Terrific Broth (Sigma) with 4% glycerol as a carbon source. Biotinylated proteins were grown in Terrific Broth with 4% glycerol and 20 μM D-biotin. Uniformly single (^15^N) and double (^13^C, ^15^N)-labeled proteins were grown in M9 minimal medium supplemented with ^15^NH_4_Cl or ^15^NH_4_Cl plus ^13^C-D-glucose.

### Biolayer Interferometry

BLI assays were performed using the Octet RED384 instrument (ForteBio). C-terminally biotinylated MYC_1-88_ was immobilized on SA biosensors (Sartorius; catalog no. 18-5019) and dipped into serial dilutions of TND proteins in Octet 384TW microplates (Sartorius; catalog no. 18-5166). Assays were performed at room temperature in 10 mM HEPES pH 7.5, 50 mM NaCl, 1 mM TCEP, 3 μM EDTA, 0.05% Tween-20, 1% BSA. Non-specific binding to the biosensors was determined using unloaded biosensors dipped into serial dilutions of TND proteins. Sensorgrams were initially processed using the Octet software v10.0, then extracted for steady-state binding analysis using the one-site binding model in GraphPad Prism v9.3.1. Independent K_D_ values were determined via 3 independent experiments, which were then averaged and plotted ± SEM for inter-TND comparisons.

### NMR Spectroscopy

NMR spectra were acquired on Bruker Avance spectrometers operating at 600 and 800 MHz equipped with cryogenic probes. All spectra were processed in NMRPipe and analyzed with SPARKY [44,45]. Non-uniformly sampled 3D spectra were reconstructed using mddNMR [46]. Proteins were buffered in NMR buffer (see above). Binding experiments with uniformly ^15^N-labeled TND proteins were performed at 298 K, and deposited assignments available on the BMRB were used to identify resonances in PNUTS (BMRB ID: 30722), TCEA1 (BMRB ID: 34535), MED26 (BMRB ID: 34540), ELOA (BMRB ID: 34536), PSIP1 (BMRB ID: 34537), HDGFL2 (BMRB ID: 34442), and MYC (BMRB ID: 26662) [7,11,18,47]. For IWS1, 3D HNCO and HNCA spectra were recorded with 25% non-uniform sampling; NH-CO and NH-CA correlations were used to confirm peaks in the HSQC based on the assignments deposited to the BMRB (ID: 34538). Unlabeled MYC_1-88_ was added to 50 μM {^15^N}-labeled TNDs at different molar equivalents, and HSQC spectra were acquired. Reciprocal binding experiments with uniformly labeled {^15^N}-MYC_1-88_ were performed at 288 K. Unlabeled TNDs were added at different molar equivalents to 50 μM {^15^N}-labeled MYC_1-88_, followed by the acquisition of HSQC spectra.

### Fluorescence Polarization Assay

FP assays were performed using a TecanM100 plate reader. N-terminally TMR-labeled MYC_2-32_ was mixed with a dilution series of TNDs (PNUTS, Elongin A, MED26) in 50 mM HEPES pH 7.0, 10 mM NaCl, 0.005% CHAPS, 1 mM TCEP and measured with excitation/emission wavelengths of 530/587 nm to record the FP signal. A constant concentration of 20 nM TMR-MYC_2-32_ peptide was used for the FP assay. FP assays were performed with four independent replicates and data was fit using the 4-parameter logistic binding model (Hill equation). Apparent K_D_ estimates were compared against the wild-type peptide values using analysis of variance (ANOVA) with p-values adjusted for multiple comparisons using the Bonferroni method. Adjusted p-values below 0.05 were considered statistically significant. Data analysis was performed in R v4.4.2 using the ‘drc’ package [48].

### Proximity Ligation Assay

Full length TND-containing proteins were cloned into the pENTR4-V5 (w71-3) plasmid (RRID: Addgene_17425), which appends an N-terminal V5-tag. These plasmids were subsequently shuttled into pLenti CMV puro DEST (w118-1) (RRID: Addgene_17452). Lentiviral particles were generated using HEK293Tv cells. The MCF10A cell line was transduced and selected using 1 µg/mL puromycin (BioShop). MCF10A cells expressing ectopic V5-tagged TND proteins were seeded at an initial density of 1x10^5^ cells/well on glass coverslips in a 12-well tissue culture dish. Cells were washed once with 1xPBS and fixed for 10 minutes with 4% formaldehyde (diluted in 1xPBS from 16% pre-made formaldehyde solution, Thermo Fisher Scientific), followed by washing three times with 1xPBS. Coverslips were then incubated with blocking buffer (2% BSA, 0.1% Triton X-100 in 1xPBS) for 1 hour at room temperature. Primary antibodies against MYC (N262; Penn Lab) and V5 (Abcam) were incubated on coverslips in primary antibody buffer (1% BSA, 0.05% Triton X-100 in 1xPBS) overnight at 4°C in a humidified chamber. PLA using Duolink^®^ In Situ Red Starter Kit Mouse/Rabbit (MilliporeSigma) was conducted according to manufacturer’s instructions, with the addition of a secondary antibody step to stain ectopic V5-TND proteins. The protocol was modified following the amplification step, where the coverslips were washed 2x in Wash Buffer B for 10 minutes and 1x in Wash Buffer A for 1 minute. The coverslips were incubated with the Alexa Fluor Goat Anti-Rabbit 488 nm antibody in secondary immunofluorescence (IF) buffer (1% BSA, 0.05% Triton X-100 in 1xPBS) for 1 hour at room temperature in the dark. Coverslips were then washed 2x in Wash Buffer A for 2 minutes and 1x in 0.01x Wash Buffer B for 1 minute, followed by mounting onto glass slides with Vectashield Mounting Medium, with DAPI (MJS BioLynx). Images were captured with a Leica SP8 confocal fluorescence microscope using the 63x oil objective. Images were quantified using Cell Profiler, using the stain for V5-TND expression to quantify expressing cells only and an equivalent number of nuclei per replicate.

## Acknowledgements

This study was funded by the Canadian Institutes of Health Research (FRN156167 to L.Z. Penn; FRN191891, FRN190363 and FRN154328 to C. H. Arrowsmith; FRN185962 to D.W. Andrews). This work was also supported by an Ontario Graduate Scholarship to T.M.G. Kenney. The authors with to thank the members of the Penn Lab for helpful discussions. NMR data were collected on spectrometers generously supported by the Princess Margaret Cancer Foundation. The Structural Genomics Consortium (SGC) is a registered charity (No. 1097737) that receives direct member funding from Amgen Inc., and Janssen Pharmaceutica NV, as well as funding from the Innovative Health Initiative Joint Undertaking (IHI JU; LIGAND-AI, grant agreement No. 101252959), the Gates Foundation and the Michael J. Fox Foundation. Through the IHI LIGAND-AI grant, SGC also receives financial and in-kind contributions from Pfizer Inc., AstraZeneca UK Limited, and Novo Nordisk A/S, Abcam Limited, Chemspace LLC, Enamine Germany GmbH, IBM Research Israel – Science and Technology Ltd., Nuvisan ICB GmbH, Thermo Fisher Scientific (Bremen) GmbH, The Hospital for Sick Children, and Vernalis (R&D) Limited.

## Authors’ Contributions

**T.M.G. Kenney**: Conceptualization, Validation, Formal Analysis, Investigation, Writing – Original Draft, Writing – Review & Editing, Visualization. **A. Mitchell**: Investigation. **J. Kale**: Investigation, Formal Analysis. **T. Thavarajah**: Investigation. **E. Branchard**: Investigation, Formal Analysis. **S. Houliston**: Investigation, Formal Analysis. **S. Duan**: Investigation. **Peter Loppnau**: Investigation. **D.W. Andrews:** Conceptualization, Resources, Writing – Review & Editing, Supervision, Funding Acquisition. **C.H. Arrowsmith:** Conceptualization, Resources, Writing – Review & Editing, Supervision, Funding Acquisition. **L.Z. Penn:** Conceptualization, Resources, Writing – Review & Editing, Supervision, Funding Acquisition.

